# Altered time course of slow wave activity in individuals with 22q11.2 Deletion Syndrome

**DOI:** 10.64898/2026.12.01.770594

**Authors:** Kathleen P. O’Hora, Rune Bøen, Hoki Fung, Charles M. Schleifer, Leila Kushan-Wells, Elizabeth Bondy, Isabelle Lee, Jennifer Xu, Natasha Reddivalam, Jared M. Saletin, Carrie E. Bearden

## Abstract

**Study objectives:** To understand the neurophysiological patterns underlying sleep disturbance in adolescents and young adults with 22q11.2 deletion syndrome (22qDel), a genetic condition which confers high risk for developmental neuropsychiatric disorders.

**Methods:** In an observational case-control study, 29 22qDel carriers and 35 typically developing (TD) controls contributed 248 nights of at-home sleep EEG recordings using a wearable headband (*Dreem 3*). Linear mixed effects models examined group differences in sleep architecture, NREM sleep physiology, and slow wave activity (SWA), as well as associations between SWA and sleep duration.

**Results:** Compared with TD controls, 22qDel carriers exhibited longer, shallower (i.e. lower proportion of N3 and a higher proportion of N2), and more fragmented (i.e. more wake after sleep onset) sleep. Although average SWA within the first hour after sleep onset did not differ significantly between groups, 22qDel carriers exhibited higher SWA during several subsequent hourly intervals and a shallower decline during the first two hours of sleep. The overall rate of SWA decline across seven hours did not differ between groups. Across participants, a shallower seven-hour SWA decline was associated with longer sleep duration.

**Conclusions:** Multi-night at-home wearable EEG revealed longer, shallower, and more fragmented sleep in adolescents and young adults with 22qDel. These differences were accompanied by a shallower early-night decline in SWA and higher SWA in the middle of the night, consistent with slower dissipation of sleep pressure, which may contribute to longer sleep duration in 22qDel carriers. Future experimental studies are required to understand the neurobiological mechanisms underlying these SWA differences and implications for sleep homeostasis.

**Statement of significance:** Sleep disturbances are common across neurodevelopmental and psychiatric disorders, yet their underlying physiology remains poorly understood. Using multi-night, at-home sleep electroencephalography in individuals with 22q11.2 deletion syndrome, a genetically defined condition associated with elevated neuropsychiatric risk, we identified differences in sleep duration, architecture, and the early-night dynamics of slow-wave activity. These findings suggest potential alterations in homeostatic sleep regulation and highlight the value of examining SWA dynamics, rather than relying solely on conventional sleep architecture or whole-night spectral measures. More broadly, they demonstrate the potential of scalable wearable EEG to investigate physiological processes relevant to sleep regulation in neurodevelopmental populations.

## INTRODUCTION

22q11.2 deletion syndrome results from a ∼1.5-3 megabase hemizygous deletion on the long arm of chromosome 22 and occurs in approximately 1 in 3,700 live births^1^. Individuals with a 22q11.2 Deletion (22qDel) are at substantially elevated risk for neurodevelopmental and psychiatric disorders, including psychosis spectrum disorders, attention deficit hyperactivity disorder (ADHD), and autism spectrum disorder (ASD)^1^. The deletion is also associated with widespread alterations in brain development, including differences in cortical thickness, surface area, and brain volume compared to controls ^2–4^. Given its well-characterized genetic etiology and elevated neuropsychiatric risk, 22qDel provides a valuable genetics-first model for investigating neurobiological processes that may contribute to shared features of these conditions, including disturbances in sleep regulation.

Sleep disturbances are common across many developmental psychiatric disorders associated with 22qDel, and are increasingly recognized as potential contributors to psychiatric symptoms and cognitive difficulties^5–10^. Moreover, interventions targeting sleep can improve various psychiatric symptoms across diagnostic categories^11–15^, highlighting sleep as a potentially modifiable, transdiagnostic treatment target. In 22qDel, subjective assessments, including self- and parent-report questionnaires^16–19^, sleep diaries^20^, and clinician-rated assessments^21,22^ have identified difficulties with sleep initiation and maintenance,^17,18,20^ which are associated with psychiatric symptoms^16,21,22^, cognitive difficulties^16,17,21^, and behavioral problems^21^. However, the limited data available using objective sleep measures, including actigraphy and EEG, have yielded less consistent findings^23–25^. Although some studies report longer sleep duration in 22qDel carriers, relative to controls^23,24^, others have not observed this difference^25^. These inconsistencies highlight the need to move beyond conventional measures of sleep duration and architecture to investigate the physiological processes that may contribute to sleep disturbances.

One approach to investigating these processes is to examine the temporal dynamics of slow-wave activity (SWA), a key physiological marker of homeostatic sleep regulation. SWA reflects synchronized cortical neuronal activity during non-rapid eye movement (NREM) sleep and is typically measured as EEG power between the 1 and 4 Hz frequency range^26^. SWA is homeostatically regulated and can serve as an objective measure of sleep need (i.e. sleep pressure), increasing with time spent awake (i.e. building sleep pressure) and dissipating with sleep (i.e. releasing sleep pressure)^27^. Alterations to this homeostatic sleep process may result in sleep disruptions. Importantly, examining changes in SWA across the sleep episode, rather than average SWA alone, may reveal alterations in sleep regulation that are not apparent from conventional sleep measures. Examining the time course of SWA may therefore provide complementary insight into sleep regulation, particularly in populations characterized by altered sleep duration or continuity. In 22qDel, longer sleep duration could plausibly be associated with greater accumulated sleep pressure at sleep onset, reflected in elevated initial SWA, or altered dissipation of sleep pressure during sleep, reflected in a shallower decline in SWA. Distinguishing between these possibilities may help clarify the physiological processes associated with sleep disturbances in this condition.

Investigating SWA dynamics requires repeated physiological measurements across sleep episodes, which can be challenging in neurodevelopmental populations. Traditional polysomnography (PSG) provides comprehensive sleep assessment but can be burdensome for individuals with sensory sensitivities, anxiety, or cognitive impairments, characteristics commonly observed in 22qDel ^28–30^. Moreover, while studies relying on a single night of sleep are sufficient for identifying sleep disorders, they may obscure stable estimation of sleep physiology which can vary night-to-night, particularly in the case of homeostatically regulated SWA^27^. Wearable EEG devices offer a scalable approach to obtaining repeated measurements of sleep physiology under naturalistic conditions^31^. Recent studies have demonstrated the feasibility of collecting multi-night wearable EEG in neurodevelopmental populations, including autistic adolescents, as well as concordance between sleep measures derived from wearable EEG and other devices^32^.

Here, we used multi-night, at-home wearable EEG to characterize sleep architecture, NREM sleep physiology and the temporal dynamics of SWA in individuals with 22qDel and typically developing controls. We hypothesized that 22qDel carriers would exhibit longer sleep duration and alterations in SWA dynamics consistent with differences in homeostatic sleep regulation. By examining SWA across multiple nights of naturalistic sleep, we sought to identify physiological features associated with sleep disturbances that are not captured by conventional measures of sleep architecture. More broadly, this approach may inform our understanding of sleep regulation in genetically defined neurodevelopmental conditions and the potential value of examining sleep physiology dynamically across neurodevelopmental and psychiatric populations.

## METHODS

### Participants

Participants were individuals with molecularly confirmed 22q11.2 deletions and demographically comparable, typically developing (TD) controls recruited from an ongoing longitudinal study of 22q11.2 copy number variants at the University of California, Los Angeles (UCLA), whose protocol is described in prior publications^28,33^. Participants with neurological or medical conditions (unrelated to a 22qDel) affecting brain structure or function, previous head trauma with loss of consciousness, insufficient English fluency, and/or substance abuse/dependence within the past 6 months were excluded from the study. Adult participants provided written informed consent and participants younger than 18 years provided written assent with the written consent of their parent/guardian. All protocols were approved by the UCLA Institutional Review Board (Protocol number: 10-001071) and followed the Declaration of Helsinki. Participant recruitment for the larger sleep study began in June 2022 and is ongoing, but the current analysis includes data up until August 2025.

### Protocol

Participants who were scheduled for an in-person study visit at UCLA (across 1 or 2 consecutive days) were invited to complete at-home wearable sleep recordings. Due to device fit requirements, sleep EEG recordings were generally limited to participants aged 12 and older, with one exception for a 10-year-old control participant who met the physical requirements (see Table 2). Participants were sent sleep devices approximately two weeks before their in-person visit. Approximately one week before their in-person visit, participants met with study staff via video call to complete an orientation. During the orientation, study staff provided information about the sleep devices, checked device fit, and taught participants how to record high-quality data. Participants were instructed to start wearing the devices at bedtime after the orientation (approximately 5-7 days before study visit) and to continue sleep recordings until the last day of their in-person study visit (number of sleep recordings per participant: 1-11). At the in-person study visit, participants completed a broader protocol of measures including clinical assessments, neuropsychological evaluation, and self- and parent-report questionnaires assessing neurobehavioral traits, sleep, and medical history. The first 10 participants completed an alternative protocol where they were instructed to complete 3 consecutive nights of recordings, while the remaining participants were instructed to complete 6-7 nights of recording. All available data were included in analysis and no a priori power analysis was conducted.

#### EEG Acquisition

At-home sleep EEG data were recorded using a wearable EEG headband (*Dreem 3, Beacon Biosignals Inc.*), which includes five dry-EEG electrodes (sampling rate: 250 Hz): two frontal (F7, F8), two occipital (O1, O2), and one ground (Fp1). The *Dreem* headband has been shown to have good reliability with gold-standard polysomnography^34^ and has been used in prior studies of neurodevelopmental disorders, including a large-scale study of autism^32^, and cognitively impaired populations^32,35–39^. Each EEG recording was stored locally on the headband and directly uploaded to the study’s data portal, where only approved study staff could access the data. Participants were encouraged to download the *Dreem* 3’s companion smartphone app, which allowed the participant to start and stop recordings from their phone and connect the headband to WiFi each morning to remotely upload the previous night’s data to the study data portal. Study staff checked the data portal each morning to ensure the data were properly recorded and uploaded and to examine the quality of the recording. If the data quality was poor or the data were not uploaded, study staff contacted the participant to troubleshoot the problem. Participants who preferred to not use the smartphone app were given instructions to start/stop the sleep recordings directly on the headband. However, in these cases the data could not be uploaded until study staff connected the headband to WiFi at the in-person visit. Participants were instructed to begin each sleep recording when they are starting to try to fall asleep (i.e. “lights out”) and stop each recording after their final awakening (i.e. “lights on”).

### EEG Data Processing

#### Preprocessing

Raw EEG data, EDF files, and text files of sleep stages derived from Dreem’s automated scoring algorithm^34^ were downloaded from the data portal for each night of recording. We conducted all analyses on portal-produced EDF files, which include pre-processing bandpass filters with a low frequency cut off of 0.4 Hz and a high frequency cutoff of 40 Hz. EEG data processing and quality control were performed using Luna (https://zzz.bwh.harvard.edu/luna/), an open-source software package. We employed semi-automated procedures within Luna (CHEP and ARTIFACT commands) to identify and remove epochs likely containing artifact, similar to procedures employed in prior research on sleep physiology in a developmental sample^40^, on all data scored as sleep (N1, N2, N3, REM) across all channels F7-O2, F8-O1, F7-F8. First, within each channel, epochs were removed if any of three Hjorth parameters (activity, mobility, complexity)^41^ were 4 standard deviations (SDs) away from the mean of all other epochs. This procedure was done twice. Channels with 30% or more epochs flagged in this procedure were removed. Next, delta and beta power was calculated using Welch’s method (overlapping 4-second windows across each 30-second epoch). Epochs were removed if the delta power was 2.5 SDs higher than the local average or if beta power was 2 times higher than the local average. After this automated procedure, cleaned data were restructured and spectrograms were visually inspected and records with broadband artifact were removed from analysis. To maximize data quality, data from the F7-F8 channel was used for all outcomes in the present analysis.

#### Sleep Architecture

Measures of sleep architecture are summarized in Table 1. These metrics were derived from the sleep staging data provided by automated sleep staging algorithm^34^. To derive these metrics, we defined sleep onset time as the first epoch of the first contiguous 90 seconds of sleep, and sleep offset time as the last epoch of sleep.

**Table 1.**
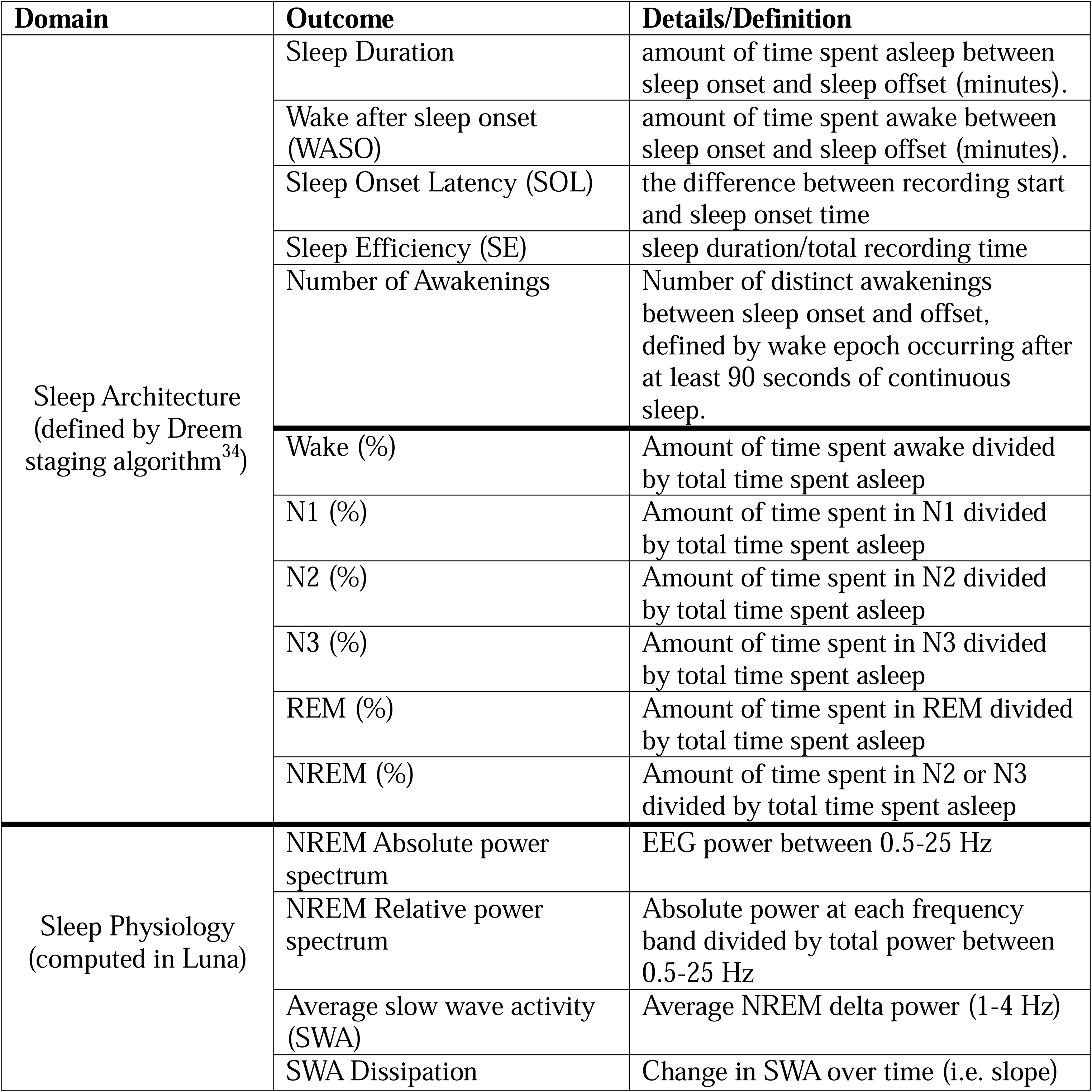
Summary of Sleep EEG outcome Measures.

#### Spectral Power Estimation

We estimated NREM spectral power between 0.5-25 Hz using Welch’s method implemented in Luna (PSD command).^42^ For each 30-second epoch, a Fast Fourier Transform was applied using 4-second segments with a 2-second overlap for consecutive segments. Absolute power was expressed in decibels (dB); relative power was calculated by dividing absolute power at each frequency by total power (absolute power in the 0.5 Hz-25 Hz band). We computed an individual power spectrum for NREM sleep (N2/N3) by averaging at each frequency bin across all artifact-free epochs.

#### Slow Wave Activity

We focused on slow wave activity (SWA) as it is a core indicator of sleep depth and SWA dynamics can reflect the dissipation of sleep pressure (and sleep need) across a night of sleep^27,43^. SWA was indexed by NREM (N2/N3) delta power (i.e., power in 1-4 Hz band). Beyond computing overall average NREM SWA, we derived hourly SWA estimates in a moving window across the night. This analysis was tailored to approximate the dissipation of sleep pressure across time. SWA was averaged across NREM within 5-minute segments of the EEG recording from sleep onset until sleep offset. For example, if a 5-minute segment did not contain NREM sleep, it would have a value of zero, but if there was a combination of REM and NREM sleep within the five-minute bin, only NREM epochs would be factored into the average. This approach was intended to characterize the temporal expression of NREM SWA across elapsed sleep time, incorporating intervals in which NREM sleep was absent. As a sensitivity analysis, we repeated these analyses treating intervals that did not contain NREM sleep as missing, thereby examining SWA dynamics conditional on the presence of NREM sleep (see Supplementary Table 1). For SWA analyses, sleep onset was defined as the first 90 seconds (three 30-second epochs) of continuous NREM sleep (N2 or N3).

### Clinical Diagnoses

Participants were assessed for ASD diagnosis by a trained clinician using gold standard diagnostic assessments, the Autism Diagnostic Interview-Revised (ADI-R)^44^ and the Autism Diagnostic Observation Schedule 2nd Edition (ADOS-2)^45,46^. The ADOS relies on a qualified examiner’s direct observation of interaction abilities and behaviors while the ADI-R interviews a parent or caretaker about the individual’s developmental history and current behavior. All other psychiatric diagnoses were assessed using the GOASSESS^47^ clinical assessment (See Jacquemont et al.^48^ for additional details). Testing was conducted by trained clinical psychology interns under the supervision of a licensed clinical psychologist.

### Statistical Analysis

All analyses were conducted using R^49^. Figures were generated using ggplot2^50^ and linear mixed effects models were conducted using lme4^51^ and lmerTest^52^. Because the current sample is not adequately powered to investigate developmental changes in sleep physiology, analyses covaried for linear age and sex. Group-by-age interactions were tested for each sleep outcome as a supplementary analysis to determine if differing age trajectories exist between 22qDel and controls.

To characterize the sleep phenotype in 22qDel carriers, we tested group differences in sleep architecture and physiology (Table 1) using linear mixed effects models with each sleep outcome being modeled by group (TD as reference group). Each night of recording was treated as a repeated measure, and each participant ID was given a random intercept. To examine group differences in sleep physiology between 22qDel carriers and TD controls, we tested group differences using the model described above applied to NREM power spectrum densities at each frequency (1-25 Hz, 1.0 Hz step size). A Benjamini-Hochberg false discovery rate (FDR) correction^53^ was applied across frequencies (25 comparisons). Separate models and FDR correction were applied to absolute power (dB) and relative power.

We investigated whether homeostatic sleep mechanisms may differ between groups by examining the temporal SWA dynamics. Specifically, SWA at the beginning of the night served as a proxy for sleep pressure at sleep onset, and SWA decay throughout the night as an indicator of sleep pressure dissipation. To examine sleep pressure at the beginning of the night, the same linear mixed effects model described above was used to test differences in the average SWA within the first hour after sleep onset between 22qDel carriers and TD control participants. To examine the dissipation of sleep pressure across the night, we employed an expanded linear mixed effects model with a group-by-time interaction. Lastly, we used linear mixed-effects models to examine whether sleep duration was associated with SWA during the first hour after sleep onset or the rate of SWA decline across the subsequent seven hours. SWA decline was quantified as the slope from a linear regression of SWA on time. In exploratory analyses, we also compared these SWA measures between 22qDel carriers with and without diagnoses of ASD, ADHD, or anxiety disorders (see Supplementary Information).

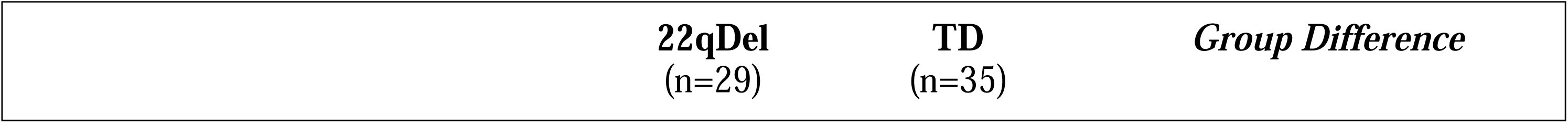

## RESULTS

### Participant Characteristics

After quality control procedures, 29 22qDel carriers provided 109 nights of recording, and 35 TD participants provided 139 nights of EEG data suitable for analysis. Four 22qDel carriers and 2 TD participants completed a follow-up sleep EEG recording approximately one year after the initial recording. These follow-up data were included in all linear mixed models (see Supplementary Table 1 for sensitivity analyses removing longitudinal timepoints). As expected, the 22qDel group had a lower average Full-Scale IQ and higher prevalence of ASD, ADHD, and anxiety disorders; there was also a trend toward fewer non-white participants in the 22qDel group. There were no significant differences in age, sex, or use of psychiatric medications (Table 2). We conducted sensitivity analyses excluding participants who reported taking antipsychotic or sleep medications (see Supplementary Table 1).

**Table 2.** Participant Characteristics.

|  |  |  |  |
|---|---|---|---|
| **Age,** Mean (SD) | 21.1 (6.3) | 20.1 (5.4) | *p*=0.502 |
| **Age Range** | 13-33 | 10-29 |  |
| **Sex,** # of males (%) | 17 (58.6%) | 15 (42.9%) | *p*=0.315 |
| **Full Scale IQ,** Mean (SD) | 79.2 (16.7) | 115.2 (17.7) | 22qDel<TD<br>*p*<0.001\*\*\* |
| **Race** |  |  | *p*=0.053 |
| **White,** n (%) | 20 (74.1%) | 14 (40%) |  |
| **Black,** n (%) | 1 (3.7%) | 2 (5.7%) |  |
| **Asian,** n (%) | 1 (3.7%) | 10 (28.6%) |  |
| **Other,** n (%) | 2 (7.4%) | 4 (11.4%) |  |
| **More than one Race,** n (%) | 3 (11.1%) | 5 (14.3%) |  |
| **Hispanic,** n (%) | 8 (29.6%) | 7 (20.6%) | *p*=0.551 |
| **Autism Spectrum Disorder,** n (%) | 14 (48.3%) | 0 (0.0%) | 22qDel>TD<br>*p*<0.001\*\*\* |
| **Psychosis spectrum disorder,** n (%) | 1 (3.4%) | 0 (0.0%) | *p*=0.450 |
| **Attention Deficit Hyperactivity Disorder,** n (%) | 17 (58.6%) | 2 (5.9%) | 22qDel>TD<br>*p*<0.001 *\*\*\** |
| **Anxiety Disorder,** n (%) | 17 (58.6%) | 7 (20.6%) | 22qDel>TD<br>*p*=0.002\*\* |
| **Total # of EEG Recordings<sup>a</sup>** | 109 | 139 |  |
| **# of EEG recordings per participant<sup>a</sup>**, Range | 1-11 | 1-11 |  |
| **# of EEG recordings per participant<sup>a</sup>**, median | 3 | 4 | *p*=0.234 |
| **Psychiatric Medications** |  |  | *p*=0.204 |
| **Antipsychotics**, n (%) | 2 (6.9%) | 0 (0.0%) |  |
| **Psychostimulants**, n (%) | 3 (10.3%) | 1 (3.4%) |  |
| **Antidepressants/Mood Stabilizer/Other Psychiatric Medications**, n (%) | 6 (20.7%) | 6 (17.1%) |  |
| **No Psychiatric medication**, n (%) | 18 (62.1%) | 28 (80.0%) |  |
| **Sleep Medication<sup>b</sup>**, n (%) | 3 (10.3%) | 0 (0%) | *p*=0.080 |
| **OSA Risk from STOP BANG** |  |  | *p*=0.490 |
| **Low Risk,** n (%) | 21 (84%) | 27 (93.0%) |  |
| **Intermediate Risk ,** n (%) | 3 (12.0 %) | 2 (6.9%) |  |
| **High Risk**, n (%) | 1 (4.0%) | 0 (0.0%) |  |
| **Sleep Macrostructure** |  |  |  |
| **Sleep Duration (min),** Mean (SD) | 462.9 (81.8) | 410.0 (95.0) | 22qDel> TD<br>β=0.56, 95% CI, 0.22 – 0.92, *p*=0.002\*\* |
| **Wake After Sleep Onset (min),** Mean (SD) | 24.7 (11.7) | 14.5 (8.6) | 22qDel >TD<br>β=0.60, 95% CI, 0.31 – 0.88 *p*<0.001\*\*\* |
| **Sleep Onset Latency,** Mean (SD) | 30.5 (19.7) | 29.7 (28.6) | β=0.15, 95% CI, -0.23 – 0.53, *p*=0.442 |
| **Sleep Efficiency (%),** Mean (SD) | 88.8 (4.4) | 90.2 (4.9) | β=-0.27, 95% CI,-0.60-0.07, *p*=0.135 |
| **Number of Awakenings** | 17.3 (5.1) | 15.5 (6.5) | β=0.33, 95% CI, -0.05-0.71, *p*=0.094 |
| **Sleep Architecture** |  |  |  |
| **Wake (%),** Mean (SD) | 11.4 (5.4) | 10.0 (7.1) | β=0.21, 95% CI, -0.13-0.53 *p*=0.210 |
| **N1 (%),** Mean (SD) | 4.4 (0.9) | 4.4 (1.6) | β=-0.07, 95% CI, -0.43 - 0.26, *p*=0.675 |
| **N2 (%),** Mean (SD) | 46.1 (3.8) | 40.9 (5.8) | 22qDel > TD<br>β=0.80, 95% CI 0.50- 1.08, *p*<0.001\*\*\* |
| **N3 (%),** Mean (SD) | 21.8 (5.1) | 25.7 (6.8) | 22qDel<TD<br>β=-0.55, 95% CI, -0.85 - -0.21, *p*=0.002\*\* |
| **REM (%),** Mean (SD) | 21.6 (4.4) | 23.6 (5.3) | β=-0.29, 95% CI, -0.62-0.04, *p*=0.102 |
| **NREM (%),** Mean (SD) | 67.9 (4.9) | 66.6 (6.1) | β=0.18, 95% CI, -0.13 – 0.48, *p*=0.275 |

<sup>a</sup>EEG recordings included in analysis after quality control procedures; <sup>b</sup>Sleep medications include trazodone and melatonin. Percentages were calculated based on the number of participants with available data for each variable. \**p*<0.05, \*\**p*<0.01, \*\*\**p*<0.001. TD=typically developing; 22qDel=22q11.2 deletion; OSA= Obstructive Sleep Apnea; NREM=non-rapid eye movement

### Differences in Sleep Architecture Between 22qDel Carriers and TD Controls

Group differences in sleep architecture are summarized in Table 2 and Figure 1. 22qDel carriers exhibited longer sleep duration and more time spent awake after sleep onset (WASO) than TD controls. There was a significant group-by-age interaction for SOL (β=0.37, 95% CI, 0.03-0.72, *p*=0.041) and sleep efficiency (β=-0.40; 95% CI, −0.73- −0.06, *p*=0.021). SOL decreased with age in control participants (β=-0.38, 95% CI, −0.64- −0.13, *p*=0.004) but did not change across age within 22qDel carriers (β=-0.01, 95% CI −0.25- 0.21, *p*=0.909). Sleep efficiency increased with age in control participants (β=0.25, 95% CI, 0.01-0.51, *p*=0.045) but did not change with age in 22qDel carriers (β=-0.14, 95% CI, −0.36- 0.08, *p*=0.204). In terms of sleep staging, 22qDel carriers exhibited a pattern of shallow sleep characterized by decreased proportion of N3 sleep and increased proportion of N2 sleep, compared to controls (Table 2). There were no other significant differences in sleep architecture between 22qDel carriers and controls, nor any significant group-by-age interactions for sleep architecture outcomes.

**Figure 1.**
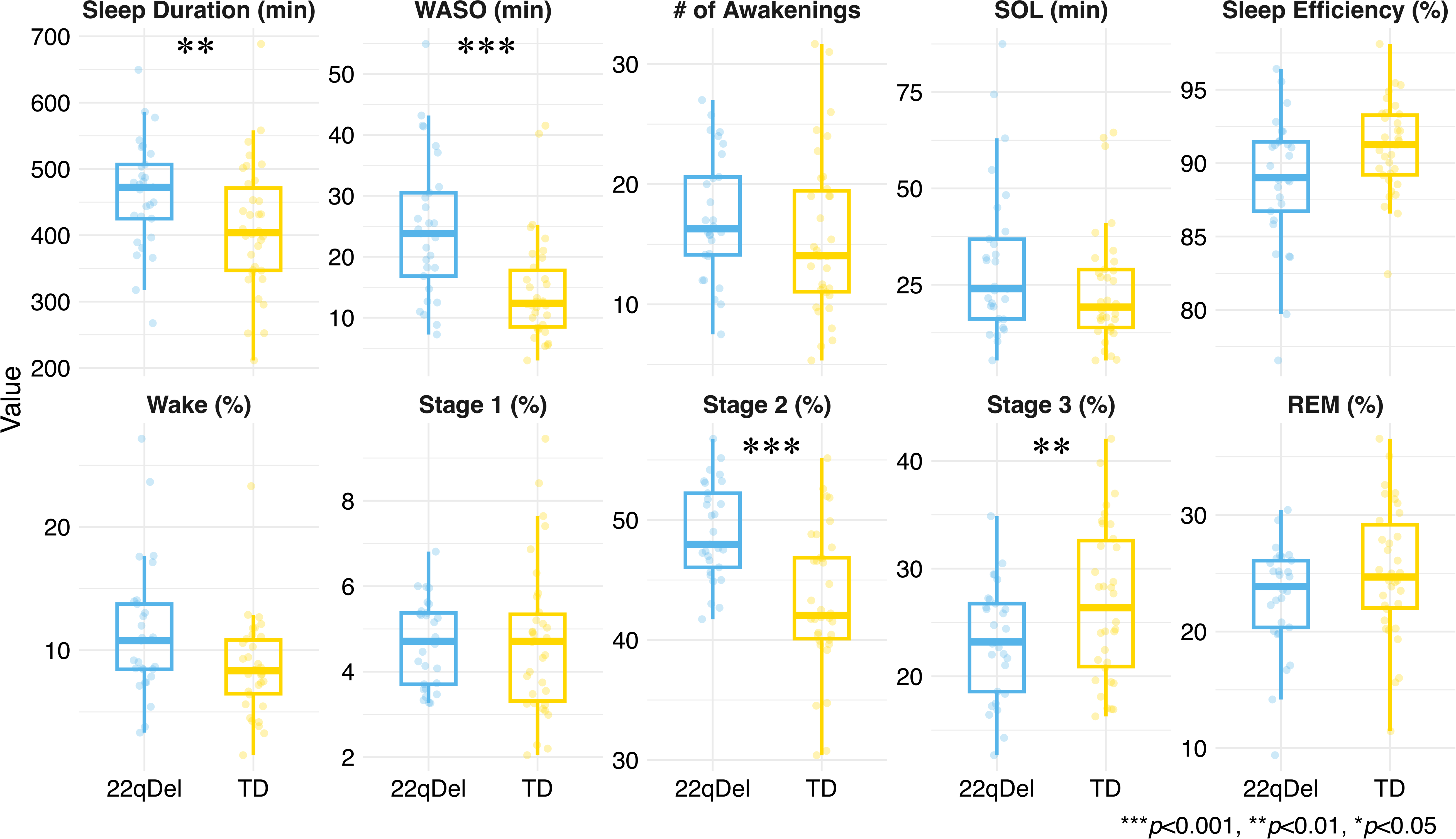
Group differences in sleep macrostructure and architecture between 22q11.2 deletion carriers (22qDel, blue) and typically developing control participants (TD, yellow). \**p*<0.05, \*\**p*<0.01, \*\*\**p*<0.001.

### Differences in NREM Power Spectrum between 22qDel Carriers and TD Controls

Figure 2 illustrates the NREM power spectrum of 22qDel carriers and TD controls. 22qDel carriers exhibited elevated NREM power across 3-25 Hz (all *p*_adj_<0.031). When accounting for differences in overall power (i.e., examining the relative power spectrum) 22qDel carriers exhibited elevated relative power only in the alpha (7-10 Hz, all *p*_adj_<0.026) and sigma range (13-15 Hz, all *p*_adj_<0.045).

**Figure 2.**
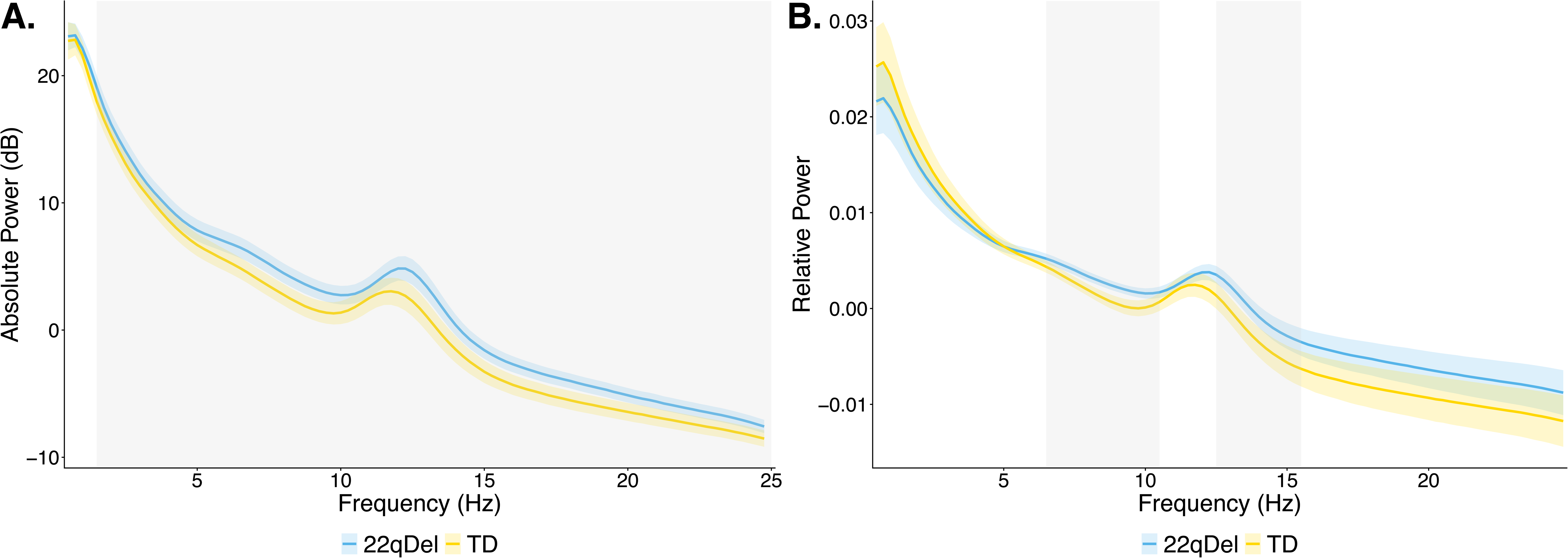
Group differences in power spectrum density during non-rapid eye movement (NREM) sleep between 22q11.2 deletion carriers (22qDel, blue) and typically developing control participants (TD, yellow) for absolute (A) and relative (B) EEG power. Statistical significance (*p*_adj_<0.05) is indicated by grey shading.

### Differences in Slow Wave Dynamics between 22qDel Carriers and TD Controls

To understand differences in homeostatic sleep mechanisms between 22qDel carriers and TD controls, we examined SWA across the night. We first examined NREM SWA per hour for the seven hours after NREM sleep onset. The average SWA in the first hour after sleep onset (when SWA is expected to be maximal) did not differ between 22qDel carriers and TD participants (β=0.27; 95% CI, − 0.14- 0.67; *p* =0.188; Figure 3A&C), suggesting no deficit in sleep pressure in 22qDel carriers. 22qDel carriers exhibited a steeper increase of SWA within this first hour than TD controls (Interaction: β=0.11; 95% CI, 0.05-0.18; *p*<0.001; Figure 3A), but this result was attenuated when only including NREM time periods (see Supplementary Table 1).

**Figure 3.**
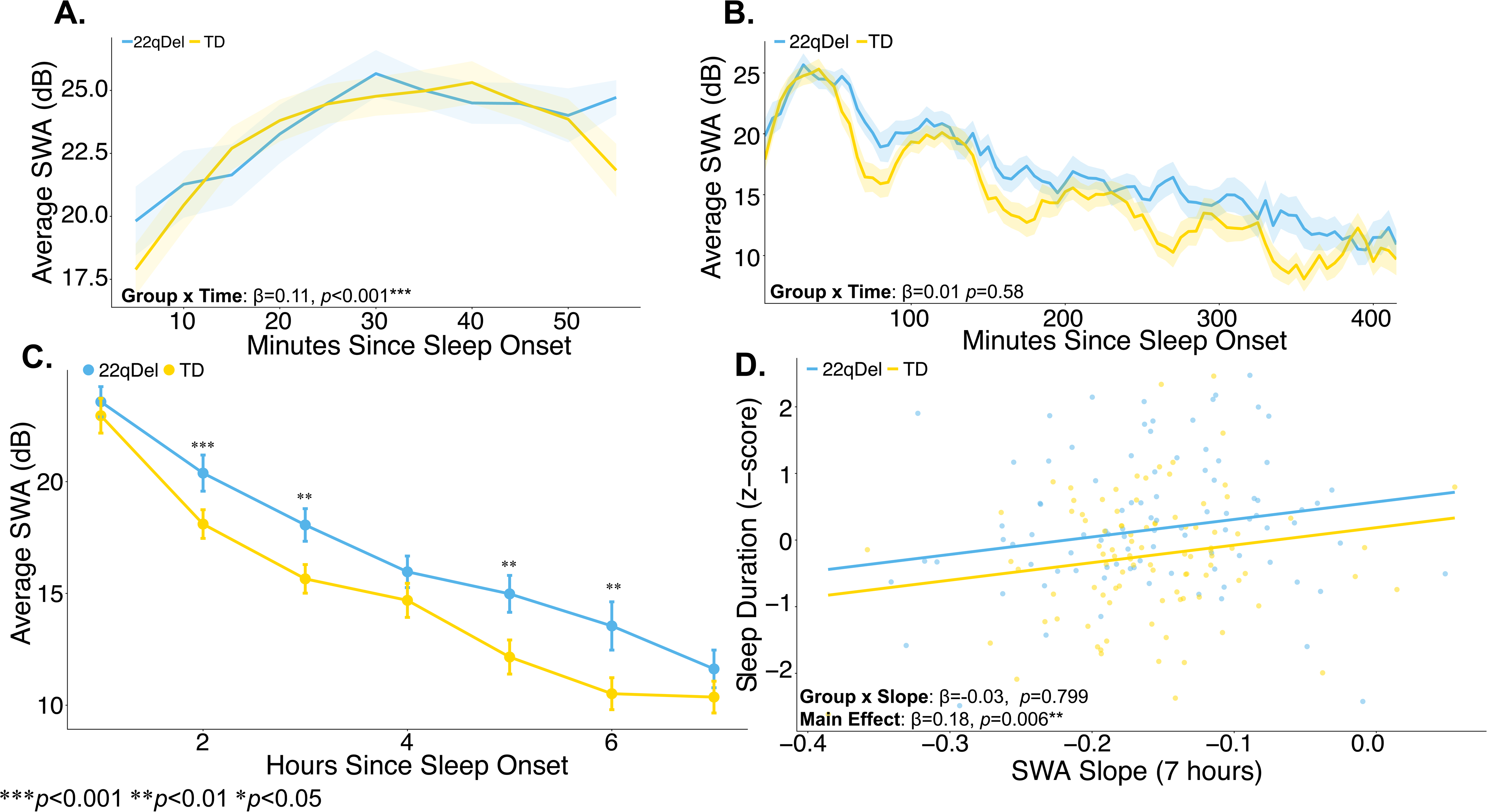
A, B) Group differences in average slow wave activity (SWA) within 5-minute bins across the first hour after sleep onset (A), first seven hours after sleep onset (B) between 22q11.2 deletion (22qDel, blue) carriers and typically developing control participants (TD, yellow). C) Group differences in average SWA for each hour after sleep onset. D) Association between sleep duration and the slope of SWA across the whole night in 22qDel carriers and TD control participants. \**p*<0.05, \*\**p*<0.01, \*\*\**p*<0.001

Across the first seven hours after sleep onset, 22qDel carriers exhibited higher average SWA in the second (β=0.61, 95%CI, 0.29 - 0.93; *p*<0.001), third (β=0.50; 95%CI, 0.16 −0.84; *p*=0.005), fifth (β=0.48; 95%CI, 0.15-0.82; *p*=0.005), and sixth (β=0.43; 95%CI, 0.17-0.69; *p*=0.001) hours compared with TD controls (Figure 3C). Although the overall rate of SWA decline across seven hours did not differ between groups (group-by-time interaction: β=0.01; 95%CI, −0.02 – 0.03; *p*=0.58), 22qDel carriers exhibit a shallower decline in SWA (i.e. less negative slope compared to controls) in the first two (Interaction: β=.07; 95% CI, 0.02 - 0.12; *p*=0.003) and three hours (Interaction: β=.05; 95% CI, 0.01 - 0.09, *p*=0.020) after sleep onset (Figure 3B). Sensitivity analyses excluding five-minute intervals without NREM sleep confirmed the group difference in SWA decline during the first two hours (β = 0.10, *p* < 0.001), but not across the first three hours (β = 0.01; p = 0.799; Supplementary Table 1). Taken together, these findings suggest altered early-night SWA dynamics in 22qDel, with the most robust group difference occurring during the first two hours of sleep.

A shallower slope of SWA decline across the seven hours following NREM sleep onset was associated with increased sleep duration across groups (β=0.18; 95% CI, 0.06-0.31; *p*=0.006; Figure 3D). This relationship remained significant when controlling for WASO (β=0.19; 95% CI, 0.07-0.31; *p*=0.005) and number of awakenings throughout the night (β=0.14; 95% CI, 0.02-0.26; *p*=0.029). There was no group-by-slope interaction for sleep duration (β=-0.03; 95% CI, - 0.25 - 0.30, *p*=0.799). However, there was a significant group-by-SWA interaction for the first hour after sleep onset (β=-0.26; 95% CI, −0.52- 0.00 *p*=0.046) in which a longer sleep duration was associated with lower average SWA within the first hour after sleep onset in 22qDel carriers (β=-0.23; 95% CI, −0.43- −0.02; *p*=0.022), but not TD control participants (β=0.03; 95% CI, −0.13- 0.19; *p*=0.743).

### Exploratory Associations Between Psychiatric Diagnoses and Slow Wave Activity

In exploratory analyses within the 22qDel group, ADHD diagnosis was associated with significantly higher average SWA within the first hour after sleep onset and a steeper decline in SWA across the seven hours after sleep onset. No significant associations were observed for ASD or anxiety disorders (see Supplementary Information).

## DISCUSSION

In this multi-night study of naturalistic sleep EEG, individuals with a 22qDel exhibited longer, shallower, and more fragmented sleep than TD control participants. We tested whether two proxy measures of the homeostatic sleep regulatory system may explain these effects: SWA at the beginning of the night as a proxy for end-of-day accumulated sleep pressure, and SWA decay throughout the night as a readout of that pressure’s ability to dissipate with sleep. Our data indicate that one of these markers, but not the other, can explain the longer sleep duration observed in 22qDel^23,24^. Specifically, 22qDel carriers did not differ from controls in SWA at sleep onset; however, they exhibited higher sleep pressure in the middle of the night and a shallower decline of sleep pressure throughout the first few hours of the night. These findings suggest that 22qDel is associated with alterations in the temporal dynamics of SWA, characterized by a slower initial decline and relatively elevated SWA during portions of the night.

Although the overall rate of SWA decline across seven hours did not differ significantly between groups, the altered early night trajectory may reflect differences in the regulation of homeostatic sleep processes. Consistent with this interpretation, and adding clarity to the sleep disturbances associated with 22qDel^23,24^, a slower decline in SWA throughout the night was predictive of longer sleep duration across both 22qDel carriers and TD control participants. Our findings are supported by another recent study reporting a shallower SWA slope in 22qDel carriers using different methods^54^. More broadly, these findings highlight the potential value of examining sleep physiology dynamically, rather than relying exclusively on conventional measures of sleep architecture or average spectral power.

Our findings extend previous studies of sleep in 22qDel by demonstrating differences in both sleep continuity and architecture using multiple nights of at-home EEG recordings. Consistent with prior reports of longer sleep duration in 22qDel^23,24^, 22qDel carriers in the present study slept approximately 53 minutes longer than controls on average. They also exhibited greater WASO, suggesting reduced sleep continuity, although the number of awakenings did not differ significantly between groups. In contrast, sleep onset latency and sleep efficiency were comparable between groups. At the level of sleep architecture, 22qDel carriers spent more of their sleep time in N2 sleep and less in N3 sleep relative to TD control participants, even when accounting for sleep duration, indicating a shift toward lighter NREM sleep. Because recordings were obtained under naturalistic conditions, differences in sleep opportunity, daily schedules, or other behavioral factors may have contributed to the longer sleep duration observed in carriers. Nevertheless, longer sleep duration has also been reported in 22qDel carriers using polysomnography under more standardized recording conditions where all participants were given unrestricted sleep opportunity^23^. Future studies incorporating measures of habitual sleep schedules and sleep opportunity will be important for distinguishing behavioral and physiological contributions to these differences.

Interestingly, from our lens of competing homeostatic sleep mechanisms, the first hour of sleep within the 22qDel carriers appeared normative: there was no difference in average SWA in the first hour after sleep onset, thus, there is no apparent deficit in the accumulation of sleep pressure throughout the day. This null effect appears consistent with the lack of differences in sleep initiation (SOL) observed in 22qDel carriers. We hypothesize these results indicate that the same immediate *need* for sleep was apparent in both groups; however, as our study did not control for time-spent-awake, this interpretation remains speculative. Despite half of our 22qDel sample meeting criteria for ASD, our results did not replicate prior evidence from children with idiopathic autism indicating difficulties in sleep initiation and lower SWA at sleep onset^55^. However, such differences are not surprising given the specific genetic etiology of our sample.

In contrast to the finding that first-hour SWA did not distinguish the groups, 22qDel carriers exhibited increased SWA in the middle of the night and a resulting slope of SWA decline that was significantly shallower in the first two hours of the night. We interpret these data to suggest a deficit in the dissipation of sleep pressure in this genetic condition. A shallower slope of SWA across the seven hours after sleep onset was associated with longer sleep duration across groups, despite finding no difference in this slope between 22qDel carriers and controls. Taken together, these data suggest that the lack of efficient sleep pressure dissipation may result in longer sleep in 22qDel as individuals take longer to discharge sleep pressure.

These findings have broader implications for understanding sleep physiology across neurodevelopmental and psychiatric conditions. Previous studies of developmental psychiatric disorders associated with 22qDel (i.e. ASD, psychosis spectrum disorders, ADHD) have reported alterations in SWA and related slow-wave measures, although findings vary across populations and methodologies^55–58^. Many studies have focused on average SWA or other measures aggregated across NREM sleep, potentially obscuring differences in how SWA evolves across the night. Our results underscore the importance of looking at sleep as a dynamic process that changes across the course of a sleep episode. Indeed, in the present study SWA differences only became apparent when examining SWA dynamics across time, suggesting that examining the time course of SWA may provide complementary information about sleep physiology in idiopathic neurodevelopmental conditions.

One possible neurobiological framework for interpreting altered SWA dynamics is the Synaptic Homeostasis Theory (SHY)^59^, which posits that sleep maintains an overall homeostasis in the brain by eliminating and refining synapses formed from learning during wakefulness. Converging evidence from animal models^60^, computational models^61,62^, and human neural recordings^63,64^, suggest that changes in synaptic strength leads to associated changes in slow waves during sleep^62^. Within this framework, the decline in SWA across the night has been proposed to reflect decreasing synaptic strength resulting from this synaptic remodeling. While our data cannot speak to this directly, it is possible the synaptic downscaling mechanisms that restore synaptic homeostasis during sleep are altered in 22qDel carriers. Genes within the 22q11.2 locus influence synaptic development and plasticity^33,65,66^. Neuroimaging and experimental studies have also identified alterations in cortical maturation and synaptic organization associated with 22qDel, including increased cortical thickness^2^ and spine density^66^ in childhood, and prolonged cortical thinning on MRI in 22qDel carriers relative to controls^33^. It is possible that synaptic differences in 22qDel carriers may be associated with altered homeostatic sleep mechanisms, resulting in the observed sleep difficulties. More experimental and neurophysiological studies with better assays of synaptic strength (e.g., TMS probes, and learning-dependent assays) across human, rodent, and in-vitro models are required to directly assess whether synaptic differences contribute to the deficit in SWA dissipation in 22qDel carriers.

Several strengths and limitations should be considered. A major strength of our study design is the use of multiple nights of at-home EEG, which enabled characterization of sleep physiology under naturalistic conditions while reducing the burden associated with laboratory polysomnography. This approach may be particularly valuable for individuals with neurodevelopmental conditions who experience sensory sensitivities, anxiety, or difficulty tolerating conventional sleep assessments^28–30^. Recent work has also demonstrated the feasibility and validity of wearable EEG approaches in neurodevelopmental populations, supporting their potential for scalable sleep phenotyping^31,32^. However, the wearable device provided a limited electrode montage; because sleep neurophysiology and microstructure have spatial specificity, these results may not generalize to other electrode locations. Automated sleep staging and the absence of standard polysomnographic channels may also introduce measurement limitations. Further limitations are posed by the nature of studying a rare population, including a wide age range and limited demographic diversity. Because sleep physiology, including SWA, changes across development^67,68^, larger longitudinal studies will be needed to characterize developmental trajectories in 22qDel. Although sensitivity analyses excluding participants taking sleep or antipsychotic medications and excluding follow-up recordings yielded broadly similar findings, some results were sensitive to how intervals without NREM sleep were handled. Furthermore, differences in sleep opportunity and daily schedules may have contributed to the longer sleep duration observed in 22qDel carriers. Lastly, despite the reduced burden of wearable EEG relative to conventional polysomnography, participants able to complete multiple nights of recording may not be representative of the broader 22qDel population.

In conclusion, our scalable methods to measure naturalistic sleep revealed longer, shallower, and more fragmented sleep, accompanied by differences in early-night SWA dynamics, in adolescents and young adults with a neurogenetic disorder that is highly penetrant for developmental neuropsychiatric disorders. Underlying this pattern of sleep disruption was a slower release of sleep pressure, particularly in the middle of the night. Although the physiological mechanisms underlying these differences remain uncertain, findings motivate further investigation of homeostatic sleep regulation in genetically defined neurodevelopmental conditions. Experimental studies manipulating sleep pressure, together with longitudinal assessments of sleep physiology, will be important for determining whether altered SWA dynamics contribute to sleep disturbances and how these processes relate to neurodevelopmental and psychiatric risk.

## Acknowledgements

We are grateful to all participants, families, and staff who contributed to data collection. Funding: National Institute of Mental Health R37MH085953, R01MH129858, U01MH101779, U01MH119736, and R21MH116473 (CEB), Simons Foundation Autism Research Initiative Explorer Award (CEB), Uytengsu-Hamilton 22q11 Neuropsychiatry Research Award (CEB), Autism Speaks Predoctoral fellowship #13530 (KPO), UCLA Center for Autism Research and Treatment Pilot Grant (CEB). Funders had no role in study design, data collection, analysis, or manuscript preparation.

