## Supplemental Information for "Altered time course of slow wave activity in individuals with 22q11.2 Deletion Syndrome"

**Supplementary Information**

**1. Results of Exploratory Analysis of Psychiatric Diagnoses and Slow Wave Activity:**

There was significantly higher average SWA within the first hour after sleep onset in 22qDel carriers with ADHD, relative to 22qDel carriers without ADHD (β=0.56, *p*=0.040). Additionally, 22qDel carriers with ADHD exhibited a steeper decline in SWA across the seven hours after sleep onset, relative to 22qDel carriers without ADHD (β=-0.58, *p*=0.032). There were no differences in SWA within the first hour after sleep onset between autistic 22qDel participants (β=0.11, *p*=0.701) and 22qDel carriers with anxiety disorders (β=0.30, *p*=0.275), relative to those without these diagnoses. Finally, there were no significant relationships between SWA slope across seven hours after sleep onset and ASD (β=0.25, *p=*0.365) or anxiety disorder diagnosis (β=-0.41, *p=*0.135) within 22qDel carriers.

**2. Sensitivity Analyses**

We conducted several sensitivity analyses repeating the main SWA analysis controlling for several potential confounding variables detailed below. Average SWA within the first hour after sleep onset did not differ between groups in any of the sensitivity analyses. Results are summarized in Supplementary Table 1.

**2a. Sensitivity analysis excluding five-minute bins with no NREM sleep:**

To determine whether investigation of NREM sleep only would yield different results, we conducted a sensitivity analysis in which five-minute time bins containing no NREM sleep were considered missing SWA data, rather than having a SWA value of 0 (as in the main analysis). Results were largely similar to the primary analysis (Supplementary Table 1): higher SWA in 22qDel carriers was retained in the second through sixth hours after sleep onset (including the fourth hour, which was not significant in the primary analysis), the overall seven-hour decline did not differ between groups, and the two-hour slope remained shallower in 22qDel carriers. However, the steeper increase in SWA across the first hour and the three-hour slope difference were no longer significant.

**2b. Sensitivity analysis removing participants who reported taking sleep medications**

To determine whether the inclusion of participants taking sleep medication in the main analysis impacted the primary results, we conducted a sensitivity analysis repeating the primary SWA analysis excluding the three 22qDel participants who reported taking sleep medications (melatonin and trazodone). Results were largely similar to the primary analysis (Supplementary Table 1), with the group difference in fourth-hour SWA attenuated to a trend-level (*p*=0.088) and the three-hour slope difference attenuated to a trend-level (*p*=0.078).

**2c. Sensitivity analysis removing participants who reported taking antipsychotic medications**

To determine whether the inclusion of participants taking antipsychotic medication impacted the primary results, we conducted a sensitivity analysis repeating the primary SWA analysis excluding the two 22qDel participants who reported taking antipsychotic medication. Results were largely similar to the primary analysis (Supplementary Table 1), with the three-hour slope difference attenuated to a trend-level (*p*=0.088).

**2d. Sensitivity analysis removing longitudinal timepoints**

To determine whether the inclusion of longitudinal timepoints (approximately one year after the first timepoint) in the main analysis impacted the primary results, we conducted a sensitivity analysis removing these follow-up timepoints. Results were similar to the primary analysis for all measures (Supplementary Table 1), including a significantly shallower SWA slope in 22qDel carriers across both the first two and first three hours after sleep onset.

**Supplementary Table 1.** Robustness of SWA findings across sensitivity analyses

| **Outcome (22qDel vs. TD)** | **Primary analysis** | **Excluding bins without NREM sleep** | **Excluding sleep medications (n=3)** | **Excluding antipsychotics (n=2)** | **Excluding follow-up visits** |
| --- | --- | --- | --- | --- | --- |
| First-hour average SWA | 0.27 [-0.14, 0.67] *p*=0.188 | 0.34 [-0.16, 0.85] *p*=0.180 | 0.28 [-0.14, 0.70] *p*=0.184 | 0.26 [-0.15, 0.67] *p*=0.214 | 0.24 [-0.17, 0.66] *p*=0.244 |
| First-hour SWA increase (group × time) | 0.11 [0.05, 0.18] *p*<0.001*** | 0.02 [-0.04, 0.08] *p*=0.499 | 0.11 [0.05, 0.18] *p*<0.001*** | 0.12 [0.06, 0.19] *p*<0.001*** | 0.13 [0.06, 0.19] *p*<0.001*** |
| **SWA by hour after sleep onset** | | | | | |
| Hour 2 | 0.61 [0.29, 0.93] *p*<0.001*** | 0.81 [0.48, 1.13] *p*<0.001*** | 0.64 [0.32, 0.97] *p*<0.001*** | 0.63 [0.31, 0.94] *p*<0.001*** | 0.62 [0.30, 0.94] *p*<0.001*** |
| Hour 3 | 0.50 [0.16, 0.84] *p*=0.005** | 0.37 [0.01, 0.73] *p*=0.046* | 0.49 [0.13, 0.85] *p*=0.008** | 0.45 [0.11, 0.80] *p*=0.011* | 0.49 [0.14, 0.83] *p*=0.007** |
| Hour 4 | 0.18 [-0.09, 0.45] *p*=0.179 | 0.42 [0.05, 0.79] *p*=0.026* | 0.24 [-0.04, 0.51] *p*=0.088 | 0.21 [-0.05, 0.46] *p*=0.111 | 0.21 [-0.08, 0.50] *p*=0.156 |
| Hour 5 | 0.48 [0.15, 0.82] *p*=0.005** | 0.42 [0.03, 0.82] *p*=0.037* | 0.49 [0.13, 0.84] *p*=0.008** | 0.49 [0.14, 0.83] *p*=0.006** | 0.50 [0.16, 0.83] *p*=0.005** |
| Hour 6 | 0.43 [0.17, 0.69] *p*=0.001** | 0.56 [0.15, 0.97] *p*=0.008** | 0.47 [0.20, 0.74] *p*<0.001*** | 0.44 [0.18, 0.70] *p*=0.001** | 0.45 [0.14, 0.77] *p*=0.006** |
| Hour 7 | 0.29 [-0.01, 0.60] *p*=0.059 | 0.25 [-0.18, 0.68] *p*=0.244 | 0.28 [-0.04, 0.60] *p*=0.081 | 0.27 [-0.04, 0.58] *p*=0.087 | 0.27 [-0.04, 0.58] *p*=0.085 |
| SWA slope, seven hours (group × time) | 0.01 [-0.02, 0.03] *p*=0.584 | -0.01 [-0.04, 0.02] *p*=0.404 | 0.00 [-0.02, 0.03] *p*=0.810 | 0.00 [-0.02, 0.03] *p*=0.762 | 0.01 [-0.02, 0.03] *p*=0.585 |
| SWA slope, first two hours (group × time) | 0.07 [0.02, 0.12] *p*=0.003** | 0.10 [0.05, 0.15] *p*<0.001*** | 0.08 [0.02, 0.13] *p*=0.003** | 0.08 [0.03, 0.13] *p*=0.002** | 0.09 [0.03, 0.14] *p*<0.001*** |
| SWA slope, first three hours (group × time) | 0.05 [0.01, 0.09] *p*=0.020* | 0.01 [-0.03, 0.04] *p*=0.799 | 0.04 [0.00, 0.08] *p*=0.078 | 0.03 [-0.01, 0.07] *p*=0.088 | 0.05 [0.01, 0.09] *p*=0.013* |

Values are β [95% CI] and *p* for the group difference (22qDel relative to TD controls), from linear mixed-effects models; β is in standard-deviation units (age- and sex-residualized). **p*<0.05, ***p*<0.01, ****p*<0.001. Hour = hour after NREM sleep onset; group × time = group difference in SWA slope. SWA=slow wave activity; NREM=non-rapid eye movement; TD=typically developing; 22qDel=22q11.2 deletion.
